# Making research their own: How early-career researchers engage in job crafting to promote their well-being

**DOI:** 10.64898/2026.12.12.773504

**Authors:** Marie D. Delcy, Mariel A. Pfeifer, Erin L. Dolan

**Author notes:** **Author for Correspondence:** Erin L. Dolan, Department of Biochemistry & Molecular Biology, University of Georgia, B204A Davison Life Sciences Building, Athens, GA, 30602.

## Abstract

Employees help maintain their well-being at work by proactively shaping aspects of their job, a phenomenon known as job crafting. Given ongoing concerns about the well-being of researchers-in-training, we conducted a study to explore whether and how early career researchers (ECRs) job crafted in their research. We interviewed 30 ECRs, including undergraduate, postbaccalaureate, and graduate researchers, about what, if anything, they did to make their research more fulfilling. We conducted thematic analysis of their responses using Wrzesniewski and Dutton’s (2001) model of job crafting as a frame. We found that ECRs made their research more fulfilling by setting clear boundaries, strategically scheduling their work, and seeking out interesting projects (task crafting). ECRs also made their research fulfilling by building relationships for feedback and a sense of camaraderie (relational crafting) and focusing on how their mundane tasks contributed to a larger scientific picture or advanced their professional growth (cognitive crafting). Finally, ECRs took steps to add fun and challenge to their daily tasks, a phenomenon known as playful work design. Our results demonstrate that ECRs job craft and playfully design their research to be more fulfilling, suggesting that teaching ECRs these strategies may be a promising avenue for promoting their well-being.

**Highlight:** In this exploratory interview study, we characterize how early career researchers proactively shaped aspects of their research and added fun to make their research more fulfilling, phenomena known as job crafting and playful work design. Teaching early career researchers these strategies may be a promising avenue for promoting their well-being.

## INTRODUCTION

Research training in the sciences is a critical phase in the transition from being a science student to being a science researcher (Pfeifer et al., 2024). This phase is characterized by the need to juggle multiple demands (e.g., coursework, teaching) while making progress on intellectually and technically challenging research (Higgins & Hartgerink, 2022; Niessen et al., 2016). Research training, especially at the graduate level, also introduces new interpersonal and professional demands. For instance, graduate students are expected to develop positive and productive working relationships, find research funding, make progress in their own learning and development, and navigate the uncertainty of research and ill-structured environment of graduate education. A systematic review found that all of these factors contribute to graduate student stress (Cho & Hayter, 2020; Levecque et al., 2017; Satinsky et al., 2021). These pressures, coupled with the self-doubt and impostor feelings typical of research training in STEM environments (Chakraverty, 2019; Chakraverty & Cotner, 2022), place early career researchers (ECRs) at elevated risk for diminished motivation and burnout, and even departure from academic career pathways (Litalien & Guay, 2015). Collectively, this research suggests that ECRs may benefit from interventions that promote well-being and reduce the potential for burnout.

Research from workplace settings suggests that employees can improve their well-being and reduce their risk of burnout by proactively shaping aspects of their work . One way that employees do this is through job crafting, which describes the ways employees proactively shape their work to better align with their interests, strengths, and values (Wrzesniewski & Dutton, 2001). Rather than accepting job roles as fixed, workers can change the tasks they perform (task crafting), cultivate supportive relationships (relational crafting), or shape the way they think about their work (cognitive crafting) to make their work more fulfilling. Job crafting is associated with greater work engagement, job satisfaction, and well-being (Hakanen et al., 2018; Slemp & Vella-Brodrick, 2013). Job crafting is thought to promote well-being because it helps to satisfy basic psychological needs: autonomy, or the need to feel in control of one’s life, choices, and actions; competence, or the need to feel capable and effective; and relatedness, or the need to have meaningful relationships and feel a sense of belonging with a group or community (Deci et al., 1991, 2017; Deci & and Ryan, 2000). Specifically, employees can experience greater **autonomy** by choosing how to organize or approach their work (task crafting) or with whom to form relationships at work (relational crafting). Employees can experience greater **competence** by selecting tasks that align with their strengths (task crafting) or by focusing on how their tasks have helped them learn and grow (cognitive crafting). Employees can experience greater **relatedness** by building relationships with coworkers or clients (relational crafting) or viewing themselves as contributing to the mission of the organization (cognitive crafting). Despite the growing body of research on job crafting and its potential for promoting well-being, job crafting is largely unexplored in academic research settings, especially among ECRs (Demerouti, 2026; Lanke et al., 2024; Rudolph et al., 2017).

ECRs may be well-positioned to engage in job crafting because research training and graduate education are relatively unstructured – there is no single “right” path. Thus, ECRs may have autonomy (Blaney et al., 2022) to choose whether and how they carry out their research tasks, with whom and how they form relationships, and how they think about their research and graduate education. ECRs may also have constraints that limit the autonomy they have to shape their research (Acharya et al., 2024; Higgins & Hartgerink, 2022). For instance, ECRs must complete degree requirements and may have advisors who prescribe when, where, how, and with whom they carry out their research (Tuma et al., 2021). This raises the question of whether and how ECRs engage in job crafting in their research.

We sought to address this question in the current study by interviewing 30 ECRs, including undergraduate, postbaccalaureate, and graduate students engaged in science research at US colleges and universities, about whether and how they proactively shaped their research experiences to make research more enjoyable and fulfilling. Using deductive thematic analysis, we examined whether ECRs described behaviors consistent with task, relational, and cognitive crafting. We also used inductive thematic analysis to identify other proactive behaviors ECRs described employing to promote their well-being during research. We describe these results here as a foundation for future efforts to understand and support ECR well-being during research training.

## METHODS

We conducted a qualitative, post-hoc analysis of semi-structured interviews with ECRs to explore whether and how they engage in job crafting during their research experience. This study is part of a larger study of researcher identity development. This study was reviewed and determined to be exempt by the University of Georgia Institutional Review Board (PROJECT00005063).

### Participants and recruitment

We report our methods for recruitment and our participant sample for the lager study elsewhere (Pfeifer et al., 2024) and describe them again here for context. We recruited ECRs from natural science disciplines, including life sciences, geosciences, oceanography, and environmental sciences, using purposeful and snowball sampling. We distributed study information by email and brief online presentations to research groups involved with National Science Foundation-funded training programs and research centers. Interested individuals completed a screening survey that assessed their research background, institutional affiliation, research focus, and demographics. To be eligible, participants needed at least two years of undergraduate education in a natural science discipline and a minimum of two months of research experience in a faculty member’s research group. Of the 57 individuals who completed the survey, we invited 35 for interviews, and 31 participated. Our sample included seven undergraduate researchers, seven postbaccalaureate researchers, ten doctoral students (pre-candidacy), and seven doctoral candidates. One interview was excluded due to recording issues, resulting in a final sample of 30 participants from 13 institutions. All participants received a $25 gift card.

### Data Collection

We previously reported our interview methods as part of a larger study (Pfeifer et al., 2024) and we describe them again here. We interviewed participants on Zoom™ using a semi-structured approach to allow the conversation to flow naturally and to allow for follow-up questions. For this study, we focused on data collected in response the following questions:

1. How, if at all, do you try to change what you do in your research to make it more fulfilling? [If participants indicated they did not try to make changes, no follow-up questions were asked.]
2. Follow-up: Do you change your tasks at all? If so, why do you do this?
3. Follow-up: Do you change the people you interact with or how you interact with these people? If so, why do you do this?
4. Follow-up: Have you changed the way you think about the work you do in your research? If so, why did you do this?

Interviews were transcribed verbatim using a professional transcription service (Rev.com) and checked for accuracy prior to analysis.

### Data Analysis

We analyzed responses to these questions using a combination of deductive and inductive thematic analysis (Hsieh & Shannon, 2005; Saldaña, 2013). We began deductively, examining the data for themes that reflected task, relational, or cognitive crafting (Wrzesniewski & Dutton, 2001). We defined task crafting as changes to the quantity, scope, or methods of one’s research tasks (e.g., taking on more or fewer tasks, changing how, when, or where tasks were completed); relational crafting as changes to the quantity or quality of research relationships (e.g., initiating, deepening, or limiting interactions with others); and cognitive crafting as psychological reframing of the meaning or purpose of one’s research.

First author MDD developed an initial codebook based on the job crafting literature (Wrzesniewski & Dutton, 2001). MDD and the other authors (MAP and ELD) then independently coded one transcript using this codebook and met to discuss and compare their coding. Based on this discussion, the team refined the codebook, and all three researchers used the refined codebook to independently code four additional transcripts, discussing and iteratively refining the codebook after each one. Once the team reached agreement on the codebook, MDD and ELD continued identifying and describing instances of each form of crafting for the remaining transcripts. After all transcripts were reviewed, the researchers engaged in axial coding within each type of crafting to identify recurring patterns in the data. While coding, we noticed that when ECRs answered no to the interview questions about whether they had changed an aspect of their research, they would sometimes also explain why they had not made a change (e.g., viewing their research as a job with fixed expectations, already having substantial autonomy, not having considered the possibility, or already finding their work enjoyable without needing to change it). We used these explanations to develop an additional “non-crafting” code for each type of crafting, which allowed us to characterize not only the forms job crafting took among ECRs who engaged in it, but also what might limit ECRs’ job crafting.

Finally, we observed that ECRs described altering their experiences with a research task, such as by listening to music or a podcast, without changing the task itself or their viewpoint of it. Because this observation did not fit the definition of job crafting, we returned to the literature and identified it as an example of playful work design (PWD). PWD is a proactive behavior distinct from job crafting in which individuals integrate elements of play into existing tasks to transform their experiential qualities (Bakker et al., 2020; Scharp et al., 2023). PWD consists of two dimensions: (1) designing fun, which utilizes strategies like humor and imagination to create light-hearted amusement; and (2) designing competition, which uses strategies like setting personal rules and creating small challenges to make work more pleasurable (Scharp et al., 2023). We added PWD as an additional theme in our analysis and reviewed all the transcripts for instances of PWD.

## RESULTS

Most of the ECRs in our study reported taking proactive steps to make their research more fulfilling. Here we describe the proactive steps they reported and how their reports aligned theoretically with job crafting and playful work design (Table 1).

**Table 1.** Proactive steps ECRs took to make their research more fulfilling. ECRs reported taking a variety of proactive steps to make their research more fulfilling, which are defined and illustrated with example quotes. All steps ECRs reported aligned with theory of job crafting (Wrzesniewski & Dutton, 2001) or playful work design (Bakker et al., 2020).

| **Steps and Definitions** | **Illustrative Quotes** |
|---|---|
| **Task crafting: Modifying and organizing research tasks to make research more fulfilling (n=22)** |  |
| **Setting boundaries:** Limiting work to certain times or places | *“I rarely work late into the evenings... it will kind of clear my brain, give me a fresh set of eyes so that when I come back, I’m not feeling drained and exhausted.”* |
| **Ordering tasks:** Scheduling or changing tasks to help maintain focus | *“If I can, I try not to do the same thing over and over again... I think doing the same thing over and over again makes it boring for me… So I try to perform different experiments.”* |
| **Choosing locations:** Selecting where to do tasks to maximize productivity | *“I guess the most recent change has been to start coming to campus to actually get work done so I could be more productive… when I'm in my room, I tend to sleep a lot.”* |
| **Aligning with interests:** Choosing or shaping tasks around curiosity, interests, or learning | *“Pursuing my own questions or my own projects is a way that I try to make it interesting for myself.”* |
| **Relational crafting: Building relationships to make research more fulfilling (n=21)** |  |
| **Seeking feedback:** Talking with others about their research | *“It is fulfilling to discuss my research with others and have them give their opinions or comments and feedback.”* |
| **Building camaraderie:** Creating a more positive interpersonal environment | *“Opening up to my team members and making a more lighthearted environment has helped... we’re all students, we’re going through the same thing.”* |
| **Cognitive Crafting: Changing thinking or perspective to make research more fulfilling (n=14)** |  |
| **Gaining perspective:** Seeing daily research tasks as part of a larger scientific effort | *“It's good to look at the bigger picture and what I'm being a part of, instead of the extreme minutia that is scientific research at the moment. I think it's just a lot of moving tiny little bars of knowledge up in all scientific fields. Looking back, it's neat to look at what you're part of.”* |
| **Focusing on impact:** Viewing research as benefiting others | *“You're not just maneuvering metabolism. You're actually trying to help people.”* |
| **Framing as investment:** Thinking about research as professional growth | *“I’m investing this time now doing these things with these people to get maybe more recognition in the future... or the skills you need.”* |
| **Playful work design (n=5)** |  |
| **Adding fun:** Integrating enjoyable activities without changing research tasks, relationships, or viewpoint | *“I put on music headphones and just start doing things, and I sing to the algae and have fun.”* |

### Modifying and Organizing Research Tasks

Twenty-two of the 30 ECRs in our study described four main ways they modified when, where, or how they carried out their research to make their experience more fulfilling: setting boundaries, structuring their schedules, choosing where to work, and seeking tasks they found personally interesting. For example, some ECRs described how they structured their workdays and weeks to maintain a work-life balance and give themselves time and space to relax and refresh. ECRs accomplished this by setting boundaries such as only working at work (not at home), avoiding email on the weekends, or not working evenings or weekends. These ECRs explained how time away from research helped them come to their research with a “fresh mind,” which ultimately make their research experience more enjoyable and fulfilling, as this ECR describes:

> Having free time for me really makes my science more enjoyable because I can just unwind from it. I’ve been going to the gym and I try to dance more. I’m taking salsa classes every Sunday. It just gives me time to breathe and decompress from science and go back with it with a fresh mind.

Other ECRs described structuring when and in what order they worked on certain research tasks to maximize their productivity in a way they found satisfying. One ECR described how their research tasks varied in intellectual demand. They navigated this by scheduling their most demanding tasks at the time of day when they would be most capable of meeting this demand. They elaborated:

> I know that I have the most focus from first thing in the morning… I need all of that focus to really read this paper or to try and interpret these results… If I know that I write best in the afternoon after I’ve had my 2 pm cup of tea. Then I do those tasks at the time when you know you’re going to be most focused on the particular task.

Other ECRs had flexibility in where they worked because of the nature of their research (e.g., computational) or the specific tasks they were working on (e.g., writing). Some ECRs chose to work on campus or in lab to help them focus and be more productive. Others chose to work off campus or outside of lab for the same reason, as this ECR explained:

> There are definitely times where I feel like I need to remove myself from that environment and go work somewhere else so I can be a little bit more focused if other people are talking or if I know that I need to be really focused on one particular task, like reading…

ECRs also described choosing what research tasks to prioritize, or finding ways to make existing tasks more engaging, to align their work with their own interests. Some ECRs sought projects that allowed them to learn new skills or solve unfamiliar problems, or pursued research questions that they had posed themselves or otherwise found interesting. Other ECRs made time for tasks they found enjoyable to offset the less enjoyable ones. For example, one ECR interspersed coding tasks to bring them moments of joy or fulfilment:

> I like to code. Sometimes there are long stretches of time when I have to be doing other things, but there are always coding projects that I have in the back of my mind. When I go through a few frustrating [bench] weeks, when I don’t really do a lot of programing, I just make myself switch to one of those coding projects and spend a day or two doing those. That always makes me feel better. I feel like coding is satisfying to me because there’s a quick sense of accomplishment.

Another ECR expressed this same sentiment about data visualization and presentations, explaining that they found it fulfilling to “think about how the [research] is going to look, visualizing what those plots will be, and putting those into a presentation and adding more art graphics to it.”

Not all ECRs described intentionally modifying their research tasks (i.e., task crafting). Some ECRs felt obligated to carry out tasks that were assigned (i.e., they perceived their autonomy was limited); this ECR explained “since I’m getting paid for the Dr. […] lab, it’s pretty much like I have to do the tasks that are expected of me in just a job-like way so I don’t really change the tasks that I’m doing.” Others felt they had a lot of autonomy and thus didn’t need to make changes, as this ECR explained: “I haven’t really changed too much since… I’ve been pretty free in what I want to do.” Yet others did not task craft their research because they had never thought to do so. Still others did not task craft because they already found their work enjoyable as it was; as one ECR explained, “I don’t think I’m deep enough into the research to [need to change it] … I’m already enjoying it.”

### Building Relationships

Twenty-one ECRs in our study described shaping who they interacted with to make their research more fulfilling (i.e., relational crafting). ECRs described shaping their research relationships for two main purposes: obtaining feedback and building camaraderie. ECRs who sought interactions for feedback felt that talking about their research was “motivating” and that conversations helped their research “go further” than what they could get from written feedback or guidance.

ECRs who built relationships for camaraderie did so in a variety of ways, including within their research groups, training programs, and online. For instance, one ECR described how friendly and collaborative relationships within the lab made their research more fulfilling:

> Getting to know the people in my lab has made it more enjoyable because I don’t know if this project would be as desirable if the people I was working with didn’t want to collaborate and work together and get to know each other. The environment we’ve created in the lab makes the project more enjoyable.

ECRs also described maintaining relationships with colleagues across physical distance or through online settings. One ECR described forming “good relationships with the people that I’m working with” and “having like fun with whatever we were doing.” They gave an example of “code-robe time” where the group would have an online meeting open while everyone was wearing pajamas and bathrobes while they coded.

For some ECRs, camaraderie came from connecting with peers who shared similar experiences or could understand the challenges of research training. One ECR described how building a relationship with another student in the same year made their research experience more fulfilling because they could figure things out together. This ECR explained how they “both started at the same time and were equally confused… Having each other explain things or asking questions to each other without like the fear of not understanding (made for) a more comfortable environment.” Another ECR noted they valued relationships with people who are not only “scientists but also friends.” They described that having friends in their research environment made it “more at ease and more enjoyable so that I could feel that I’m accompanied and that I’m not alone.” In contrast, another ECR described that they worked primarily independently, which they felt limited their opportunities to develop relationships that shaped their research. They described, “I’m not really working with anyone except for undergrad students, and it’s not working with them… It’s just me working, they shadow.” For this ECR, the fact that the undergraduates just observed them and did not collaborate on the research limited their relationships.

While some ECRs described actively cultivating relationships, other ECRs described their relationships as growing naturally over time. One ECR elaborated that they didn’t choose who they worked with by “switching people out,” but that their relationships evolved to make their experience more satisfying: “As we became closer, our relationships changed. We were able to just talk about how we were feeling more so about just research.” This illustrated that active relational crafting is not the only way peer relationships could develop to promote well-being.

### Changing Thinking or Perspective

Fourteen ECRs described changing how they thought about their research in three main ways to make their research more meaningful and fulfilling: gaining perspective, focusing on impact, and framing as investment. ECRs in our study described that day-to-day research tasks could be mundane, tedious, or annoying, and that changing their thinking could help them maintain a positive outlook. ECRs who described gaining perspective on their research described intentionally reflecting on how their daily tasks contributed to a larger scientific picture. One ECR described it as a “mindset.” They tried to look past the “tasks and annoying stuff” to “what the purpose of it is,” to appreciate how they were contributing to a larger scientific endeavor.

Other ECRs focused on how their research had an impact by making a difference for their communities or colleagues. One described how their research was for “a good cause,” explaining how “it really does feel like what we do is for the community in general, not just for the [specimens] and not just for us to turn out papers.” Another described how their research products were used by others, explaining, “It feels more like I’m doing this work not just for myself but more for other people because the software that I write is open source… We’ve invested a lot of energy into making it very accessible to other researchers.” Reflecting on the impact of their research made it feel more valuable and worthwhile.

Some ECRs focused less on their research progress or products and more on their own learning and development. Framing their research as an investment in themselves and their growth made it more fulfilling. One ECR explained:

> [I see my research] more like investing, seeing this job not as, ‘I’m getting paid this much for this many hours a day,’ and more like, ‘I’m investing this time now doing these things with these people to get maybe more recognition in the future or jobs or just the skills that you need to do all these techniques.

Another ECR echoed this sentiment, describing how they framed their research experience in terms of establishing their own qualifications and completing their program. They explained, “It’s less about the work that I’m doing as a scientist and more about the work that I’m doing for the program so that I have the qualifications of a scientist.”

### Integrating Fun into Research

ECRs in our study reported taking steps to make their research more enjoyable without changing their tasks, relationships, or thoughts, which is known as playful work design. Specifically, five ECRs described listening to music, podcasts, or television while completing repetitive tasks. One ECR described how this made tedious but necessary work more tolerable, noting that “a lot of [their research tasks] can feel very manual.” They explained that they appreciated the “mindless work” because it presented an opportunity to do something fun amidst their more challenging tasks because they could be “just sitting by myself with a podcast or music… I think that makes it all enjoyable.”

## DISCUSSION

Our findings show that, despite being in environments where they may have limited autonomy, ECRs engage in job crafting – actively shaping where, when, how, and with whom they conduct their research to make their experience more fulfilling. The ways ECRs crafted their work were broadly consistent with how employees job craft in other workplace settings. This result is exciting for two reasons. First, it serves as a proof of principle that job crafting is feasible in academic research training environments. Second, research shows that job crafting is a skill that can be taught and learned (Oprea et al., 2019). Workshops that guide employees in mapping their current job tasks, relationships, and mindset, and then redesigning them to better align with their strengths and interests, have been shown to increase job crafting behavior and work engagement (van Wingerden et al., 2017). Given that job crafting can be learned and engaging in job crafting improves well-being, our work suggests that job crafting could be a lever for fostering ECR well-being.

Our results can serve as examples for ECRs to learn how to job craft to bolster their well-being. For example, ECRs made their research more fulfilling by carrying out their research tasks at specific times and in selected spaces. This may be particularly fruitful when ECRs are working on tasks that aren’t inherently constrained to the field or lab, such as writing, reading literature, or conducting computational work. Other ECRs made their research more fulfilling by switching between more and less enjoyable research tasks. However, there may be a “sweet spot” for crafting strategies. For instance, biological research sometimes demands care for animals, cells, or experiments outside of standard work hours, meaning that task crafting strategies like setting firm boundaries around when research happens may not always be feasible for ECRs whose research involves live organisms or time-sensitive procedures. Similarly, switching between tasks too often might limit focus and productivity because attention paid to a prior task can linger and impair performance on the next one (Leroy, 2009; Rubinstein et al., 2001). Future research should explore whether and how different forms of job crafting might enhance or limit ECRs’ outcomes, including their well-being and research productivity.

Cognitive crafting, which was reported by half of the ECRs in our study, may also have a “sweet spot” – too little and ECRs may miss the opportunity to bolster their well-being, and too much may leave critical issues unaddressed. For instance, an ECR who may be struggling to make research progress should be encouraged to ask for help rather than just thinking differently about their research. Faculty mentors can help ECRs decide when to cognitively craft by noticing when ECRs should persist through a struggle and focus on what they are learning, how they are improving, and how their work is important (cognitive crafting). Faculty mentors can also help ECRs recognize when their efforts are not paying off and when they should change what they are doing rather than just changing how they are thinking. However, some circumstances may lie beyond what either cognitive crafting or individual mentors can address. For example, when negative experiences with mentors or lab environments persist, intervention from the student’s dissertation committee or graduate program may be necessary.

ECRs in our study also made their research more enjoyable through playful work design (PWD) (Bakker et al., 2020; Scharp et al., 2023). PWD is theorized to have two dimensions: adding fun and adding competition. ECRs in our study added fun rather than competition, most often by listening to music or podcasts while completing manual or repetitive research tasks. Although job crafting and PWD are both proactive behaviors, they operate in different ways. Job crafting changes the content, relationships, or meaning of work, while PWD changes the immediate experience of work by making existing tasks more enjoyable when the tasks themselves cannot be changed. ECRs could help each other identify opportunities to design fun into the routine or tedious tasks that are an unavoidable part of research. Future research should examine whether PWD, like job crafting, can be intentionally taught or encouraged among ECRs, and whether it offers benefits beyond job crafting for ECRs’ well-being.

### Limitations

Our sample spanned multiple training stages and research domains, a strength that allowed us to explore a broad “problem space” and develop a fuller picture of what job crafting can look like across natural science research environments. However, this also means that our findings may not generalize across specific disciplines or training stages. Our data were collected as part of a larger study not explicitly designed to explore job crafting or playful work design, so we may have missed forms or approaches that a study designed specifically to capture job crafting or playful work design would reveal. Additionally, our qualitative, interview-based design did not allow us to test whether job crafting was protective for ECRs’ well-being; research designed to test causality is needed to establish this link. Finally, although ECRs in our study primarily described crafting their research. It may be important to consider how ECRs craft other aspects of their training, such as their coursework and teaching responsibilities, as some activities may be more amenable to crafting and more influential for promoting well-being.

## ACKNOWLEDGMENTS

We are grateful to our participants for sharing their time and perspectives. We are also grateful to members of the Social Psychology of Research Experiences and Education (SPREE) research group for feedback on work in progress and drafts of this manuscript. This material is based upon work supported by the National Science Foundation’s Center for Chemical Currencies of a Microbial Planet (C-CoMP) under award number OCE-2019589; this is C-CoMP publication #106. This is the National Science Foundation’s. Any opinions, findings, and conclusions or recommendations expressed in this material are those of the author(s) and do not necessarily reflect the views of the National Science Foundation.

